# Calculating the number of epigenetic age tests needed to differentiate interventional signal from noise in cohorts and individuals

**DOI:** 10.64898/2026.11.27.769739

**Authors:** Maxim N. Shokhirev, Adiv A. Johnson

## Abstract

Using replicate datasets and principal component (PC) epigenetic clocks, we modeled the sample sizes required to differentiate technical noise from real interventional signal across single-arm, two-arm, and individual-level study designs. We observed substantial performance differences between clocks for effect sizes ranging from 0.1 to 5 years. For a 1-year effect size and a two-arm design, the total number of tests required ranged from 12 (pcGrimAge in buccal) to 688 (pcHannum in blood). Effect sizes of 0.1 and 0.25 years frequently required hundreds to thousands of samples. Our findings establish minimum sample size benchmarks for designing interventional trials using epigenetic clocks.

## Main

The goal of the aging clock space (Galkin et al., 2020) is to someday measure biological age, an elusive concept that, like health, cannot be presently quantified with a single test (Johnson, 2026). While next-generation epigenetic aging clocks based on DNA methylation are significantly associated with age-related outcomes (Mavrommatis et al., 2025), they are subject to technical and biological noise (Higgins-Chen et al., 2022; Komaki et al., 2022; Koncevicius et al., 2024; Seale et al., 2026; Sehgal et al., 2026b; Shokhirev and Johnson, 2025; Shokhirev et al., 2024). Across technical replicates, intraclass correlation (ICC) values of epigenetic clocks can be significantly improved via principal components (PCs) (Higgins-Chen et al., 2022; Shokhirev and Johnson, 2025). PCs suppress clock noise by minimizing the ability of any given CpG to influence the overall result.

Given the spread of remaining noise observed in technical replicate data, it is intriguing to consider how many tests are needed to confidently detect an interventional signal for a cohort pre- and post-treatment, for a cohort two-arm study, and for longitudinal testing of an individual. To answer this, we collated four publicly available blood and buccal technical replicate datasets across Mendeley Data (https://data.mendeley.com/) and the Gene Expression Omnibus database (Clough and Barrett, 2016). From here, we applied a modeling approach to determine how many tests must be run to detect a significant change for various effect sizes using publicly available PC clocks.

We began by deriving expressions for the number of tests needed, *k*, for all experimental designs. For a given dataset and clock, delta age (epigenetic age – chronological age) was modeled as *Δ*_*ij*_ *=θ*_*i*_ *+ ε*_*ij*_, with between-subject variance 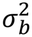 and measurement error variance 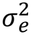, so that 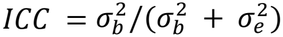 and 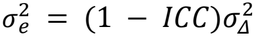, where 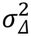 is the population variance of delta age, and must be estimated for each clock and dataset. Variance components were estimated from duplicate tests with lme4 (Bates et al., 2015), modeling predicted epigenetic age as a natural spline of chronological age (degrees of freedom selected by AIC) with a random intercept per sample, accounting for non-linear dependence of delta age on chronological age. Effects were standardized as *δ = τ*/*σ*_*Δ*_, where *τ* is the true change in delta age. Three designs were considered: single-arm pre/post testing of *k* subjects, two independent arms of *k* subjects each with pre/post testing, and one subject tested *k* times at evenly spaced intervals over one year, with *τ* defined respectively as the mean within-subject change, the between-arm difference in change, and the total change over the window. In each design the test statistic has noncentrality

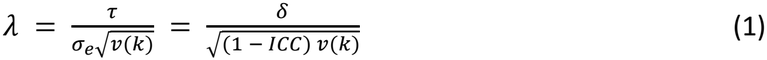

with *v*(*k*) *=* 2/*k* and *df = k* − 1 (pre/post), *v*(*k*) *=* 4/*k* and *df =* 2(*k* − 1) (two arms), and *v*(*k*) *=* 12(*k* − 1)/[*k*(*k +* 1)] and *df = k* − 2 (trend, from the least-squares slope variance for evenly spaced times). The required *k* was the smallest integer for which two-sided power under the noncentral t distribution with *df* degrees of freedom reached 0.80 at *α =* 0.05. Please see the Supplementary Methods for additional details and the R code utilized.

We applied this approach to read methylation datasets with known technical replicates from buccal and blood tissues. Starting with an adult buccal dataset with 50 technical replicates measured on Infinium Methylation EPIC v2.0 methylation arrays (Figure 1A), we see a mean absolute replicate difference (MRD) of approximately one year or less across all PC clocks (Figure 1B-F). Both pcGrimAge and pcHorvath1 were especially reproducible in this dataset, with only six or 10 tests respectively needed to see a one-year effect size for the pre/post design (Figure 1G). Similarly, both pcGrimAge and pcHorvath1 only required 12 and 28 tests to see a one-year effect size, respectively, in a multi-arm design (Figure 1H). Longitudinal testing of a single individual required a test every two months with pcGrimAge to detect a one-year difference over a one-year period while pcHorvath1 required 17 tests (Figure 1I).

**Figure 1.**
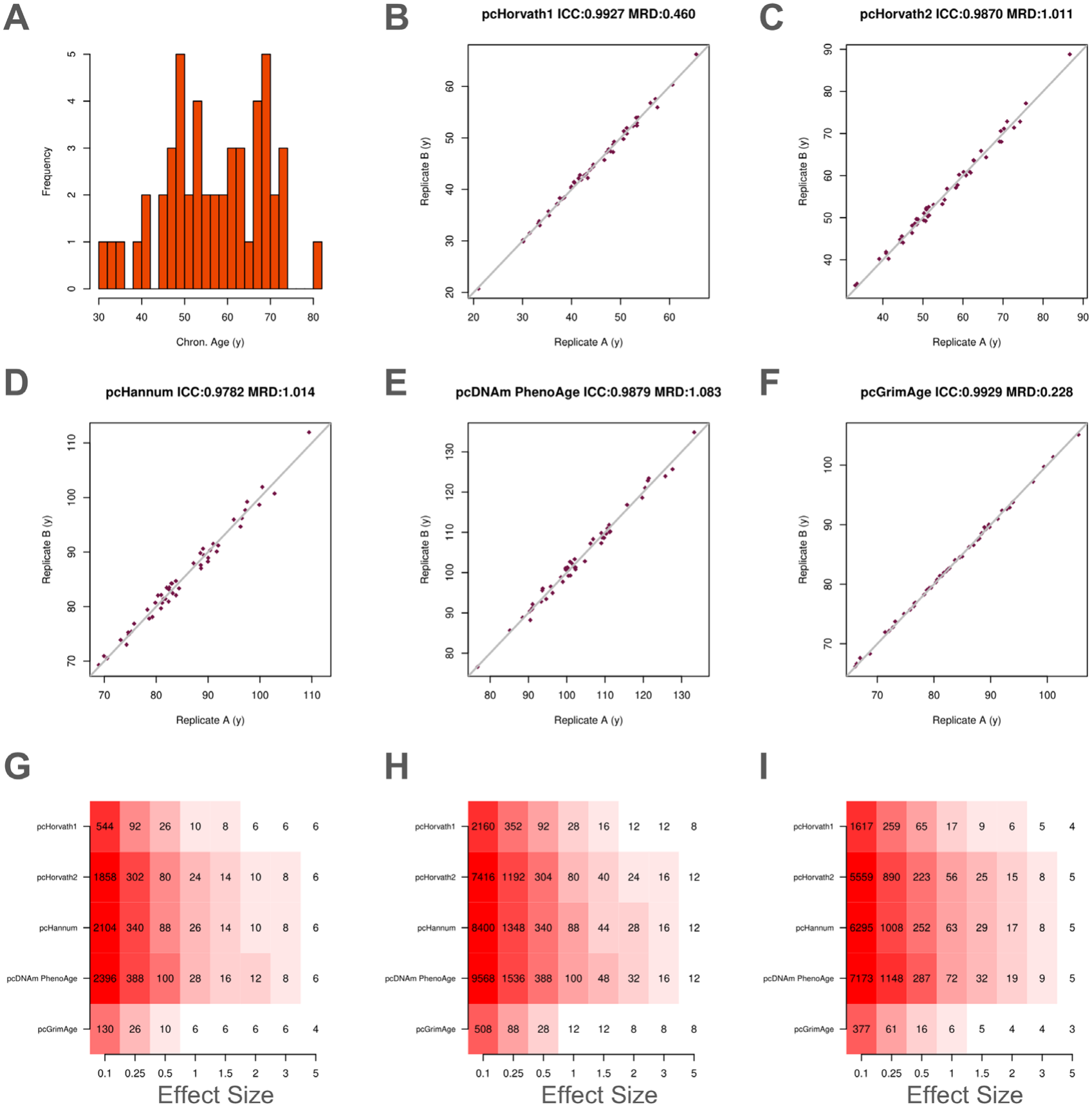
Number of tests needed to see an effect in an adult buccal dataset. A) Histogram of chronological ages for replicate samples. B-F) PC-corrected clocks were used to estimate age for all replicate samples. Scatterplots show predicted ages for each pair. ICC stands for intraclass correlation coefficient and MRD stands for mean absolute replicate difference in years. G) Heatmap showing the number of tests needed for pre/post study design (two tests per individual) as a function of effect size and clock. H) Heatmap showing the number of tests needed to detect an effect size difference between arms for a given clock (two tests per individual per arm). I) Heatmap showing the number of evenly spaced timepoints needed to detect an effect size change in delta age over a one-year period for a given clock. Heatmaps are colored on a log scale. The relevant adult buccal dataset is 10.17632/72h6tht2c8.1 in Mendeley Data. This dataset contains 50 technical replicate pairs run on the Infinium Methylation EPIC v2.0 methylation array.

Looking at an adult blood Infinium HumanMethylation450K dataset containing 128 replicate pairs (Figure 2A), the PC-trained clocks showed MRDs ≤ two years (Figure 2B-F), with pcDNAm PhenoAge and pcGrimAge performing especially well (Figure 2E,F). However, both pcDNAm PhenoAge and pcGrimAge respectively required at least 30 and 18 tests to detect a one-year effect size in a pre/post design (Figure 2G), 104 and 60 tests to respectively detect a between arm difference (Figure 2H), and 73 and 40 evenly-spaced timepoints to respectively detect a one-year/year change (Figure 2I). Similar patterns were present in additional, smaller buccal (Supplementary Figure S1) and blood (Supplementary Figure S2) datasets, with younger buccal samples proving to be the most reproducible (Supplementary Figure S1). In general, we observed higher reproducibility in the buccal datasets and conclude that clocks with ICCs higher than 0.99 are needed to achieve the most cost-effective testing. Furthermore, effect sizes less than 0.5 years often required hundreds if not tens of thousands of tests across all three designs.

**Figure 2.**
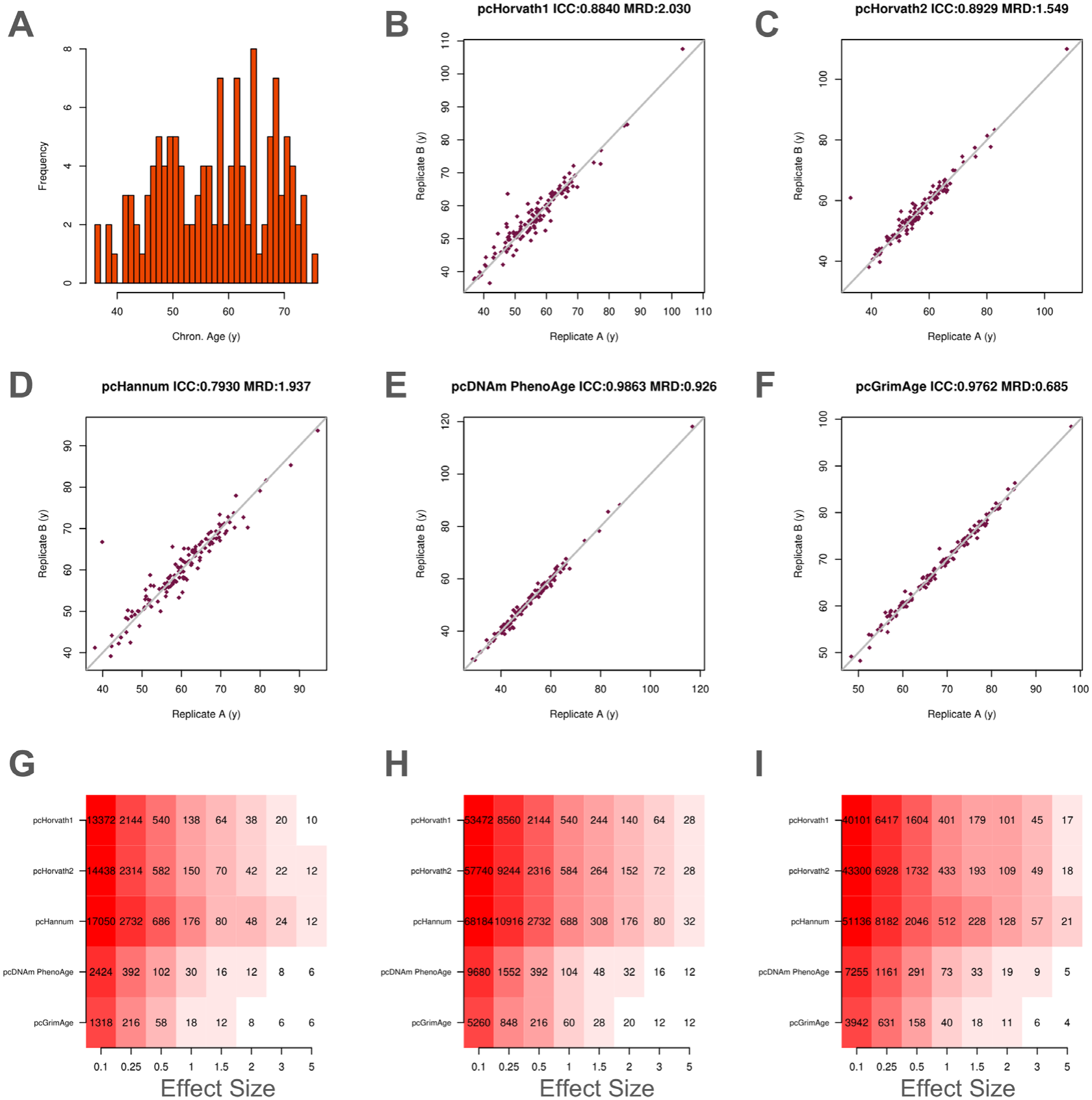
Number of tests needed to see an effect in an adult blood dataset. A) Histogram of chronological ages for replicate samples. B-F) PC-corrected clocks were used to estimate age for all replicate samples. Scatterplots show predicted ages for each pair. ICC stands for intraclass correlation coefficient and MRD stands for mean absolute replicate difference in years. G) Heatmap showing the number of tests needed for pre/post study design (two tests per individual) as a function of effect size and clock. H) Heatmap showing the number of tests needed to detect an effect size difference between arms for a given clock (two tests per individual per arm). I) Heatmap showing the number of evenly spaced timepoints needed to detect an effect size change in delta age over a one-year period for a given clock. Heatmaps are colored on a log scale. The relevant adult blood dataset is GSE174422 in the Gene Expression Omnibus database. This dataset contains 128 technical replicate pairs run on the Infinium HumanMethylation450K array.

These results have important and timely implications given how prevalent it has become to assess epigenetic clocks in clinical trials (Sehgal et al., 2026a). As effect sizes for interventions that decrease next-generation clocks were previously found to range from 0.21 years to 6.33 years (Johnson and Sinclair, 2026), our findings indicate that results must be carefully interpreted in the context of effect size and sample number. Trials should be designed around the typical spread of noise seen for clocks and this should guide decision-making around how many participants to enroll. Our results also make it clear that not all PC clocks are equivalently reproducible and, for both PC and non-PC clocks, only top-performing models should be considered for interventional testing. Importantly, these analyses are optimistic as they emphasize estimates from technical replicates. The number of tests should be adjusted to account for additional biological noise. To maximize practical usability, further efforts are warranted to buffer clocks against both technical and biological noise.

## Acknowledgements

The authors are grateful to all of the individuals who enabled this research by making anonymized methylomic data publicly available. We are extremely grateful to Dr. Nikolai Shokhirev for useful discussion and feedback.

## Author Contributions

MNS performed the analyses. MNS and AAJ contributed to all other aspects of this work, including design, writing, editing, and interpretation.

## Data Availability

The buccal replicate data is available in Mendeley Data under the identifier 10.17632/72h6tht2c8.1 (https://data.mendeley.com/datasets/72h6tht2c8/1). The remaining three replicate datasets were procured from the Gene Expression Omnibus database and their identifiers are GSE226085 (buccal), GSE174422 (blood), and GSE55763 (blood).

## References

Bates, D., Mächler, M., Bolker, B., Walker, S., 2015. Fitting Linear Mixed-Effects Models Using lme4. Journal of Statistical Software 67, 1–48.

Clough, E., Barrett, T., 2016. The Gene Expression Omnibus Database. Methods Mol Biol 1418, 93–110.

Galkin, F., Mamoshina, P., Aliper, A., de Magalhaes, J.P., Gladyshev, V.N., Zhavoronkov, A., 2020. Biohorology and biomarkers of aging: Current state-of-the-art, challenges and opportunities. Ageing Res Rev 60, 101050.

Higgins-Chen, A.T., Thrush, K.L., Wang, Y., Minteer, C.J., Kuo, P.L., Wang, M., Niimi, P., Sturm, G., Lin, J., Moore, A.Z., Bandinelli, S., Vinkers, C.H., Vermetten, E., Rutten, B.P.F., Geuze, E., Okhuijsen-Pfeifer, C., van der Horst, M.Z., Schreiter, S., Gutwinski, S., Luykx, J.J., Picard, M., Ferrucci, L., Crimmins, E.M., Boks, M.P., Hagg, S., Hu-Seliger, T.T., Levine, M.E., 2022. A computational solution for bolstering reliability of epigenetic clocks: Implications for clinical trials and longitudinal tracking. Nat Aging 2, 644–661.

Johnson, A.A., 2026. Biological Age: A New Concept or a Linguistic Pivot? Rejuvenation Res, 15491684261473058.

Johnson, A.A., Sinclair, D.A., 2026. Turning back time: a comprehensive list of interventions that decrease next-generation epigenetic aging clocks in humans. Front Genet 17, 1836446.

Komaki, S., Ohmomo, H., Hachiya, T., Sutoh, Y., Ono, K., Furukawa, R., Umekage, S., Otsuka-Yamasaki, Y., Minabe, S., Takashima, A., Tanno, K., Sasaki, M., Shimizu, A., 2022. Evaluation of short-term epigenetic age fluctuation. Clin Epigenetics 14, 76.

Koncevicius, K., Nair, A., Sveikauskaite, A., Sestokaite, A., Kazlauskaite, A., Dulskas, A., Petronis, A., 2024. Epigenetic age oscillates during the day. Aging Cell 23, e14170.

Mavrommatis, C., Belsky, D.W., Ying, K., Moqri, M., Campbell, A., Richmond, A., Gladyshev, V.N., Chandra, T., McCartney, D.L., Marioni, R.E., 2025. An unbiased comparison of 14 epigenetic clocks in relation to 174 incident disease outcomes. Nat Commun 16, 11164.

Seale, K., Dwaraka, V., Giosan, I.M., Mendez, T., Smith, R., 2026. Fasting Status and Epigenetic Clock Stability: Implications for Aging Research. bioRxiv, 2026.2006.2004.729731.

Sehgal, R., Borrus, D., Armstrong, J.F., Gonzalez, J., Kasamoto, J., Markov, Y., Priyanka, A., Smith, R., Carreras-Gallo, N., Lasky-Su, J., Dwaraka, V.B., Corley, M.J., Higgins-Chen, A., 2026a. Responsiveness of epigenetic aging biomarkers to longevity interventions in humans. Nat Med.

Sehgal, R. D S.B., Gonzalez, J., Markov, Y., Higgins-Chen, A., Alzheimer’s Disease Neuroimaging, I., 2026b. Biological Versus Technical Reliability of Epigenetic Clocks and Implications for Disease Prognosis and Intervention Response. Aging Cell 25, e70635.

Shokhirev, M.N., Johnson, A.A., 2025. Analysis of variability and epigenetic age prediction across microarray and methylation sequencing technologies. Geroscience 47, 6631–6638.

Shokhirev, M.N., Torosin, N.S., Kramer, D.J., Johnson, A.A., Cuellar, T.L., 2024. CheekAge: a next-generation buccal epigenetic aging clock associated with lifestyle and health. Geroscience 46, 3429–3443.

