## Supporting Information for "Calculating the number of epigenetic age tests needed to differentiate interventional signal from noise in cohorts and individuals"

### SUPPLEMENTARY METHODS AND CODE

#### 1. Measurement model

Epigenetic age acceleration (delta age, $\Delta$) was defined as predicted epigenetic age adjusted for chronological age. For subject $i$ and replicate assay $j$, the observed value was modeled as

$$\Delta_{ij} = \theta_i + \varepsilon_{ij} \tag{1}$$

where $\theta_i$ is the true delta age of the subject and $\varepsilon_{ij}$ is measurement error. The true values vary across the population with subject variance $\sigma_b^2$. Measurement errors have mean zero and within-subject variance $\sigma_e^2$, and are independent of each other and of $\theta_i$. Because the two components are independent, the variance of a single observation in the population is their sum,

$$\sigma_\Delta^2 = \sigma_b^2 + \sigma_e^2 \tag{2}$$

where $\sigma_\Delta$ is the standard deviation of delta age that would be observed if each member of the population were measured once.

#### 2. Reliability and its relation to measurement error

Assay reliability was summarized by the intraclass correlation coefficient (ICC), the fraction of observed variance attributable to true subject differences:

$$ICC = \frac{\sigma_b^2}{\sigma_b^2 + \sigma_e^2}, \qquad \sigma_e^2 = (1 - ICC)\sigma_\Delta^2 \tag{3}$$

The second expression follows from rearranging the first together with Equation 2, and it is the substitution that allows every sample size below to be written in terms of ICC. ICC depends on the population in which it is estimated, because $\sigma_b^2$ does. It must therefore be computed on the delta age scale. An ICC computed on predicted epigenetic age across a wide chronological age range is inflated by chronological age variance and overstates reliability for this purpose. Since $\sigma_e^2$ is the same on either scale, the two are related by

$$ICC_\Delta = 1 - (1 - ICC_{EA})\frac{\sigma_{EA}^2}{\sigma_\Delta^2} \tag{4}$$

where $ICC_{EA}$ and $\sigma_{EA}^2$ refer to predicted epigenetic age.

#### 3. Estimation of ICC

Variance components were estimated from duplicate assays of samples spanning the age range of the study population. For each clock, predicted epigenetic age was modeled as a natural cubic spline of chronological age with a random intercept per sample using lme4 (Bates et al., 2015). Spline degrees of freedom (1 to 6) were selected by minimum AIC under maximum likelihood, and the selected model was refit by restricted maximum likelihood. The random-intercept variance was taken as $\sigma_b^2$ and the residual variance as $\sigma_e^2$. The spline term removes the dependence of predicted age on chronological age, so the resulting ICC is on the delta age scale required by Equation 3.

#### 4. Effect size and power criterion

Let $\tau$ denote the true change in delta age attributable to the intervention, expressed in standardized form as

$$\delta = \frac{\tau}{\sigma_{\Delta}} \tag{5}$$

so that $\delta = 0.5$ corresponds to half a population standard deviation of delta age. Two properties of variance are used repeatedly below. For independent quantities $X$ and $Y$, $Var(X \pm Y) = Var(X) + Var(Y)$, so that differencing accumulates rather than cancels noise. For the mean of $k$ independent quantities each with variance $\sigma^2$, the variance is $\sigma^2/k$. In each design, the estimator $\hat{\tau}$ is unbiased for $\tau$ and has variance of the form

$$Var(\hat{\tau}) = \sigma_e^2 \, v(k) \tag{6}$$

where $k$ is the number of subjects or tests and $v(k)$ is a design-specific variance factor derived below. Dividing $\tau$ by the standard error of $\hat{\tau}$ and substituting Equations 3, 5 and 6 gives the noncentrality parameter of the test statistic,

$$\lambda = \frac{\tau}{\sigma_e \sqrt{v(k)}} = \frac{\delta}{\sqrt{(1 - ICC) \, v(k)}} \tag{7}$$

which measures how many standard errors the true effect lies from zero. With $df$ degrees of freedom, the statistic follows a noncentral t distribution, and two-sided power at significance level $\alpha$ is

$$1 - \beta = P(T_{df,\lambda} > t_{1-\alpha/2,df}) + P(T_{df,\lambda} < -t_{1-\alpha/2,df}) \tag{8}$$

The required sample size was taken as the smallest integer $k$ for which Equation 8 met or exceeded the target, with $\alpha = 0.05$ and $1 - \beta = 0.80$. Because power increases monotonically with $k$ in all three designs, this integer is unique.

#### 5. Design 1: single-arm pre/post

Each of $k$ subjects are measured once before and once after the intervention. Assuming a common effect $\tau$ and stable true delta age over the study interval,

$$\Delta_{i,pre} = \theta_i + \varepsilon_{i1}, \qquad \Delta_{i,post} = \theta_i + \tau + \varepsilon_{i2} \tag{9}$$

The within-subject difference is

$$d_i = \Delta_{i,post} - \Delta_{i,pre} = \tau + \varepsilon_{i2} - \varepsilon_{i1} \tag{10}$$

in which the subject-specific term $\theta_i$ cancels, so that between-subject variance does not enter the design. The two error terms are independent, giving $Var(d_i) = 2\sigma_e^2$. The estimator is the mean of the $k$ differences, with variance $2\sigma_e^2/k$. Therefore

$$v(k) = \frac{2}{k}, \qquad df = k - 1 \tag{11}$$

#### 6. Design 2: two independent arms with pre/post testing

Each of $k$ subjects per arm is measured before and after either the intervention (arm A) or control (arm B). Within each arm, Equation 10 applies unchanged, so every subject contributes a difference $d_i$ with variance $2\sigma_e^2$, and each arm mean $m_A$ or $m_B$ has variance $2\sigma_e^2/k$. The quantity of interest is the between-arm difference in change, $\tau = \tau_A - \tau_B$, which accounts for any change in the control arm arising from placebo response, seasonality or regression to the mean.

It is estimated by $m_A - m_B$. Because the arms contain different subjects, their means are independent and the variances add, so that

$$Var(m_A - m_B) = \frac{4\sigma_e^2}{k}, \qquad v(k) = \frac{4}{k}, \qquad df = 2(k - 1) \tag{12}$$

where $k$ is the number of subjects per arm and total enrollment is $2k$. Relative to Design 1, the variance factor doubles because the contrast combines two independent arm means, and total enrollment is approximately four times larger for the same $\delta$.

#### 7. Design 3: single-subject longitudinal trend

One subject is measured $k$ times at evenly spaced intervals over an observation window of length $W$. With sampling times expressed as fractions of the window, $t_j = (j - 1)/(k - 1)$ for $j = 1, \ldots, k$, delta age is modeled as a linear trend,

$$\Delta_j = a + bt_j + \varepsilon_j \tag{13}$$

where $a$ is delta age at the start of the window and $b$ is the change accumulated across the full window, so that $\tau = b$, or $\tau = rW$ for a drift at rate $r$ per year. Because only one subject is observed, there is no between-subject term, and ICC enters only through $\sigma_e^2$. The ordinary least squares slope can be written as a weighted sum of the observations,

$$\hat{b} = \frac{\sum(t_j - \underline{t})\Delta_j}{S_{tt}}, \qquad S_{tt} = \sum(t_j - \underline{t})^2 \tag{14}$$

where $S_{tt}$ is the spread of the sampling times. Applying the variance rules to this weighted sum gives $Var(\hat{b}) = \sigma_e^2/S_{tt}$, so slope precision depends on how widely the tests are spread across the window, with tests near the center contributing little. For evenly spaced times on [0, 1], $\underline{t} = 1/2$, and the sum of squared deviations of the integers $0, \ldots, k - 1$ about their mean is $k(k - 1)(k + 1)/12$. Dividing by $(k - 1)^2$ yields the spread and, from it, the design terms

$$S_{tt} = \frac{k(k + 1)}{12(k - 1)}, \qquad v(k) = \frac{12(k - 1)}{k(k + 1)}, \qquad df = k - 2 \tag{15}$$

where the intercept and slope use two degrees of freedom. The factor of 12 reflects the variance of evenly spaced points on a unit interval, approximately 1/12. For a fixed biological rate $r$, $\tau = rW$ and the required $k$ scales approximately with $W^{-2}$, so extending the observation window is more effective than increasing sampling frequency within it.

#### 8. Software and libraries

Analyses were performed in R 4.5.0. Raw IDAT files were read and normalized with minfi 1.54.1 (Aryee et al., 2014) using noob background and dye-bias correction (Triche et al., 2013). Series metadata and processed methylation matrices were retrieved from GEO with GEOquery 2.76.0 (Davis and Meltzer, 2007), and tabular data were handled with data.table 1.18.4 and dplyr 1.2.1. Principal component versions of the epigenetic clocks were computed with the published PC-clock implementation (Higgins-Chen et al., 2022). Variance components were estimated with lme4 (Bates et al., 2015) together with natural cubic splines from the base splines package, and sample sizes were computed using the base R t distribution functions.

#### 9. Code

The functions below implement the power criterion of Equation 8 with the design-specific terms derived above. The function power_t evaluates two-sided or one-sided power from the noncentral t distribution, and each sample size function increments $k$ until that power reaches the target, returning the smallest sufficient value. The final function estimates the variance components for one clock and returns the ICC and $\sigma_{\Delta}$ that the sample size functions require; optimizer settings and error handling present in the full script are omitted for brevity.

```
# Two-sided or one-sided power of a t test with noncentrality ncp on df degrees
# of freedom; shared by all three sample size functions.
power_t <- function(ncp, df, alpha = 0.05, two_sided = TRUE) {
  if (two_sided) {
    tcrit <- qt(1 - alpha / 2, df)
    pt(tcrit, df, ncp, lower.tail = FALSE) + pt(-tcrit, df, ncp)
  } else {
    pt(qt(1 - alpha, df), df, ncp, lower.tail = FALSE)
  }
}

# Design 1: subjects needed to detect a mean within-person change of delta.
k_from_sd_e <- function(delta, sd_e, alpha = 0.05, pow = 0.80,
                        two_sided = TRUE, kmax = 1e6) {
  for (k in 2:kmax) {
    df <- k - 1                     # k independent within-person differences
    se <- sd_e * sqrt(2 / k)        # Var(mean difference) = 2 * sd_e^2 / k
    if (power_t(delta / se, df, alpha, two_sided) >= pow) return(k)
  }
  NA_integer_
}

k_from_icc <- function(delta, sd_total, icc, ...)
  k_from_sd_e(delta, sd_total * sqrt(1 - icc), ...)

# Design 2: subjects PER ARM for a between-arm difference in change of delta.
k_two_arm_from_sd_e <- function(delta, sd_e, alpha = 0.05, pow = 0.80,
                                two_sided = TRUE, kmax = 1e6) {
  for (k in 2:kmax) {
    df <- 2 * (k - 1)               # two groups of k differences
    se <- sd_e * sqrt(4 / k)        # Var(contrast) = 4 * sd_e^2 / k
    if (power_t(delta / se, df, alpha, two_sided) >= pow) return(k)
  }
  NA_integer_
}

k_two_arm_from_icc <- function(delta, sd_total, icc, ...)
  k_two_arm_from_sd_e(delta, sd_total * sqrt(1 - icc), ...)

# Design 3: evenly spaced tests within a window of length years.
k_trend <- function(d_per_year, years, icc, sd_total = 1, alpha = 0.05,
                    pow = 0.80, two_sided = TRUE, kmax = 1e6) {
  delta <- abs(d_per_year) * years            # total change over the window
  sd_e  <- sd_total * sqrt(1 - icc)           # single-measurement noise
  for (k in 3:kmax) {
    df <- k - 2
    se <- sd_e * sqrt(12 * (k - 1) / (k * (k + 1)))  # Var(slope) = sd_e^2 / S_tt
    if (power_t(delta / se, df, alpha, two_sided) >= pow) return(k)
  }
  NA_integer_
}

# ICC and total SD on the delta age scale for one clock, from replicate assays.
icc_from_replicates <- function(result, clock) {
```

```
  form <- function(df) as.formula(sprintf(
    "%s ~ ns(Age, df = %d) + (1 | Replicate.ID)", clock, df))
  fits  <- lapply(1:6, function(df) lmer(form(df), data = result, REML = FALSE))
  m     <- lmer(form(which.min(sapply(fits, AIC))), data = result, REML = TRUE)
  vc    <- as.data.frame(VarCorr(m))
  var_b <- vc$vcov[vc$grp == "Replicate.ID"]   # sigma^2_b
  var_e <- vc$vcov[vc$grp == "Residual"]       # sigma^2_e
  list(icc = var_b / (var_b + var_e), sd_total = sqrt(var_b + var_e))
}
```

#### 10. Worked example

The framework was applied to duplicate blood DNA methylation profiles from the Sister Study (GEO accession GSE174422). Series metadata were retrieved with GEOquery, chronological age and the duplicate identifier were parsed from the sample characteristics, IDAT files were normalized as described in Section 8, and PC clock ages were computed for every array. The two arrays of a duplicate pair share a replicate identifier, which is the grouping factor in the variance components model of Section 3. The resulting ICC and $\sigma_\Delta$ were passed to the sample size functions. The listing below ends with one clock and one effect size, expressed in years of delta age, to give a single value of $k$ for each of the three designs; the reported results repeat this step across all clocks and a grid of effect sizes.

```
# Example: duplicate blood methylation profiles from the Sister Study (GSE174422).

# 1. Series metadata from GEO
gse  <- getGEO("GSE174422", GSEMatrix = FALSE)
meta <- as.data.frame(data.table::rbindlist(
  lapply(GSMList(gse), function(gsm)
    as.data.frame(lapply(Meta(gsm), paste, collapse = " | "),
                  stringsAsFactors = FALSE)), fill = TRUE))

# 2. Parse chronological age and the duplicate identifier
grab <- function(pattern, x) regmatches(x, regexpr(pattern, x, perl = TRUE))
meta$Age <- as.numeric(grab("(?<=age:\\s)[0-9.]+", meta$characteristics_ch1))
meta$DuplicateID <- grab("(?<=duplicate_id:\\s)[0-9]+_R[0-9]+C[0-9]+",
                         meta$characteristics_ch1)
meta$Female <- TRUE                    # Sister Study participants are female

# 3. Match each GSM to its IDAT basename
idats <- list.files("GSE174422_RAW/", pattern = "Red.idat")
meta$Basename <- sapply(meta$geo_accession,
                        function(id) sub("_Red.idat", "", idats[grep(id, idats)]))

# 4. Read IDATs, apply noob normalization, extract beta values
betas <- getBeta(mapToGenome(preprocessNoob(
  read.metharray.exp(base = "GSE174422_RAW/", targets = meta))))

# 5. PC clock ages for every array
result <- calcPCClocks("PC-Clocks-main/", t(betas), datPheno = meta)

# 6. Give the two arrays of each duplicate pair a shared replicate identifier
result$Replicate.ID <- NA
for (i in seq_len(nrow(result))) {
  if (is.na(result$Replicate.ID[i])) {
    j <- grep(result$DuplicateID[i], result$Basename)[1]
    result$Replicate.ID[c(i, j)] <- i
  }
}
result$Replicate.ID <- as.factor(result$Replicate.ID)
```

```
# 7. Variance components for one clock, then k for all three designs
vc     <- icc_from_replicates(result, "PCGrimAge")
effect <- 1                            # years of delta age to detect

k_pre_post <- k_from_icc(effect, vc$sd_total, vc$icc)           # subjects
k_two_arm  <- k_two_arm_from_icc(effect, vc$sd_total, vc$icc)   # subjects per arm
k_trend_1y <- k_trend(effect, years = 1,                        # tests in one year
                      icc = vc$icc, sd_total = vc$sd_total)
```

#### 11. References for Supplementary Methods


Aryee, M.J., Jaffe, A.E., Corrada-Bravo, H., Ladd-Acosta, C., Feinberg, A.P., Hansen, K.D., Irizarry, R.A., 2014. Minfi: a flexible and comprehensive Bioconductor package for the analysis of Infinium DNA methylation microarrays. Bioinformatics 30, 1363-1369.

Bates, D., Mächler, M., Bolker, B., Walker, S., 2015. Fitting Linear Mixed-Effects Models Using lme4. Journal of Statistical Software 67, 1 - 48.

Davis, S., Meltzer, P.S., 2007. GEOquery: a bridge between the Gene Expression Omnibus (GEO) and BioConductor. Bioinformatics 23, 1846-1847.

Higgins-Chen, A.T., Thrush, K.L., Wang, Y., Minteer, C.J., Kuo, P.L., Wang, M., Niimi, P., Sturm, G., Lin, J., Moore, A.Z., Bandinelli, S., Vinkers, C.H., Vermetten, E., Rutten, B.P.F., Geuze, E., Okhuijsen-Pfeifer, C., van der Horst, M.Z., Schreiter, S., Gutwinski, S., Luykx, J.J., Picard, M., Ferrucci, L., Crimmins, E.M., Boks, M.P., Hagg, S., Hu-Seliger, T.T., Levine, M.E., 2022. A computational solution for bolstering reliability of epigenetic clocks: Implications for clinical trials and longitudinal tracking. Nat Aging 2, 644-661.

Triche, T.J., Jr., Weisenberger, D.J., Van Den Berg, D., Laird, P.W., Siegmund, K.D., 2013. Low-level processing of Illumina Infinium DNA Methylation BeadArrays. Nucleic Acids Res 41, e90.

### SUPPLEMENTARY FIGURE LEGENDS

**Figure S1. Number of tests needed to see an effect in a younger buccal dataset.** A) Histogram of chronological ages for replicate samples. B-F) PC-corrected clocks were used to estimate age for all replicate samples. Scatterplots show predicted ages for each pair. ICC stands for intraclass correlation coefficient and MRD stands for mean absolute replicate difference in years. G) Heatmap showing the number of tests needed for pre/post study design (two tests per individual) as a function of effect size and clock. H) Heatmap showing the number of tests needed to detect an effect size difference between arms for a given clock (two tests per individual per arm). I) Heatmap showing the number of evenly spaced timepoints needed to detect an effect size change in delta age over a one-year period for a given clock. Heatmaps are colored on a log scale. The relevant Illumina Infinium MethylationEPIC v1.0 buccal dataset is GSE226085.

**Figure S2. Number of tests needed to see an effect in another adult blood dataset.** A) Histogram of chronological ages for replicate samples. B-F) PC-corrected clocks were used to estimate age for all replicate samples. Scatterplots show predicted ages for each pair. ICC stands for intraclass correlation coefficient and MRD stands for mean absolute replicate difference in years. G) Heatmap showing the number of tests needed for pre/post study design (two tests per individual) as a function of effect size and clock. H) Heatmap showing the number of tests needed to detect an effect size difference between arms for a given clock (2 tests per individual per arm). I) Heatmap showing the number of evenly spaced timepoints needed to detect an effect size change in delta age over a one-year period for a given clock. Heatmaps are colored on a log scale. The relevant Infinium HumanMethylation450K blood dataset is GSE55763.

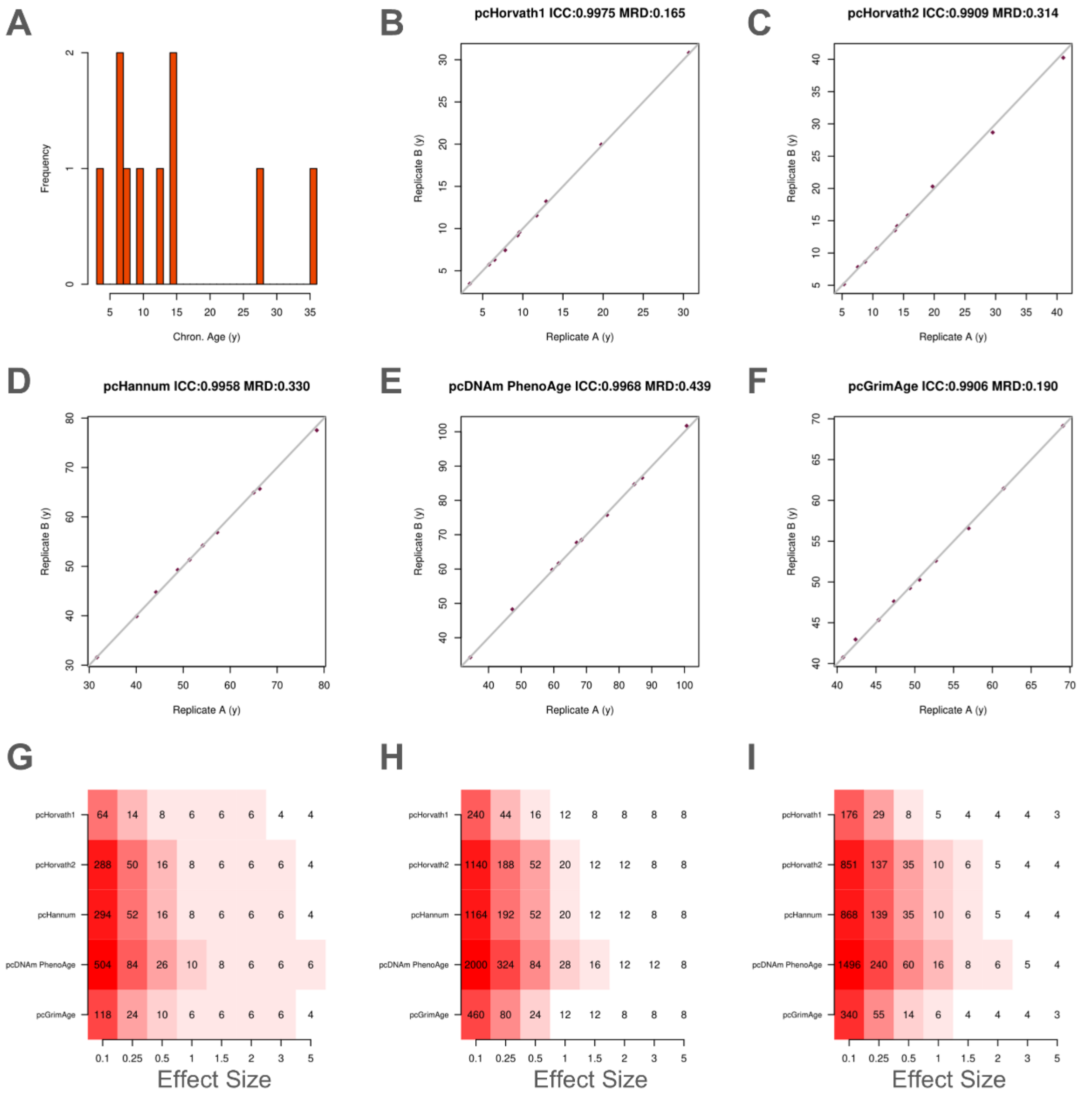
A
Frequency
0 1 2
5 10 15 20 25 30 35
Chron. Age (y)
B
pcHorvath1 ICC:0.9975 MRD:0.165
Replicate B (y)
5 10 15 20 25 30
5 10 15 20 25 30
Replicate A (y)
C
pcHorvath2 ICC:0.9909 MRD:0.314
Replicate B (y)
5 10 15 20 25 30 35 40
5 10 15 20 25 30 35 40
Replicate A (y)
D
pcHannum ICC:0.9958 MRD:0.330
Replicate B (y)
30 40 50 60 70 80
30 40 50 60 70 80
Replicate A (y)
E
pcDNAm PhenoAge ICC:0.9968 MRD:0.439
Replicate B (y)
40 50 60 70 80 90 100
40 50 60 70 80 90 100
Replicate A (y)
F
pcGrimAge ICC:0.9906 MRD:0.190
Replicate B (y)
40 45 50 55 60 65 70
40 45 50 55 60 65 70
Replicate A (y)
G
pcHorvath1 64 14 8 6 6 6 4 4
pcHorvath2 288 50 16 8 6 6 6 4
pcHannum 294 52 16 8 6 6 6 4
pcDNAm PhenoAge 504 84 26 10 8 6 6 6
pcGrimAge 118 24 10 6 6 6 6 4
0.1 0.25 0.5 1 1.5 2 3 5
Effect Size
H
pcHorvath1 240 44 16 12 8 8 8 8
pcHorvath2 1140 188 52 20 12 12 8 8
pcHannum 1164 192 52 20 12 12 8 8
pcDNAm PhenoAge 2000 324 84 28 16 12 12 8
pcGrimAge 460 80 24 12 12 8 8 8
0.1 0.25 0.5 1 1.5 2 3 5
Effect Size
I
pcHorvath1 176 29 8 5 4 4 4 3
pcHorvath2 851 137 35 10 6 5 4 4
pcHannum 868 139 35 10 6 5 4 4
pcDNAm PhenoAge 1496 240 60 16 8 6 5 4
pcGrimAge 340 55 14 6 4 4 4 3
0.1 0.25 0.5 1 1.5 2 3 5
Effect Size

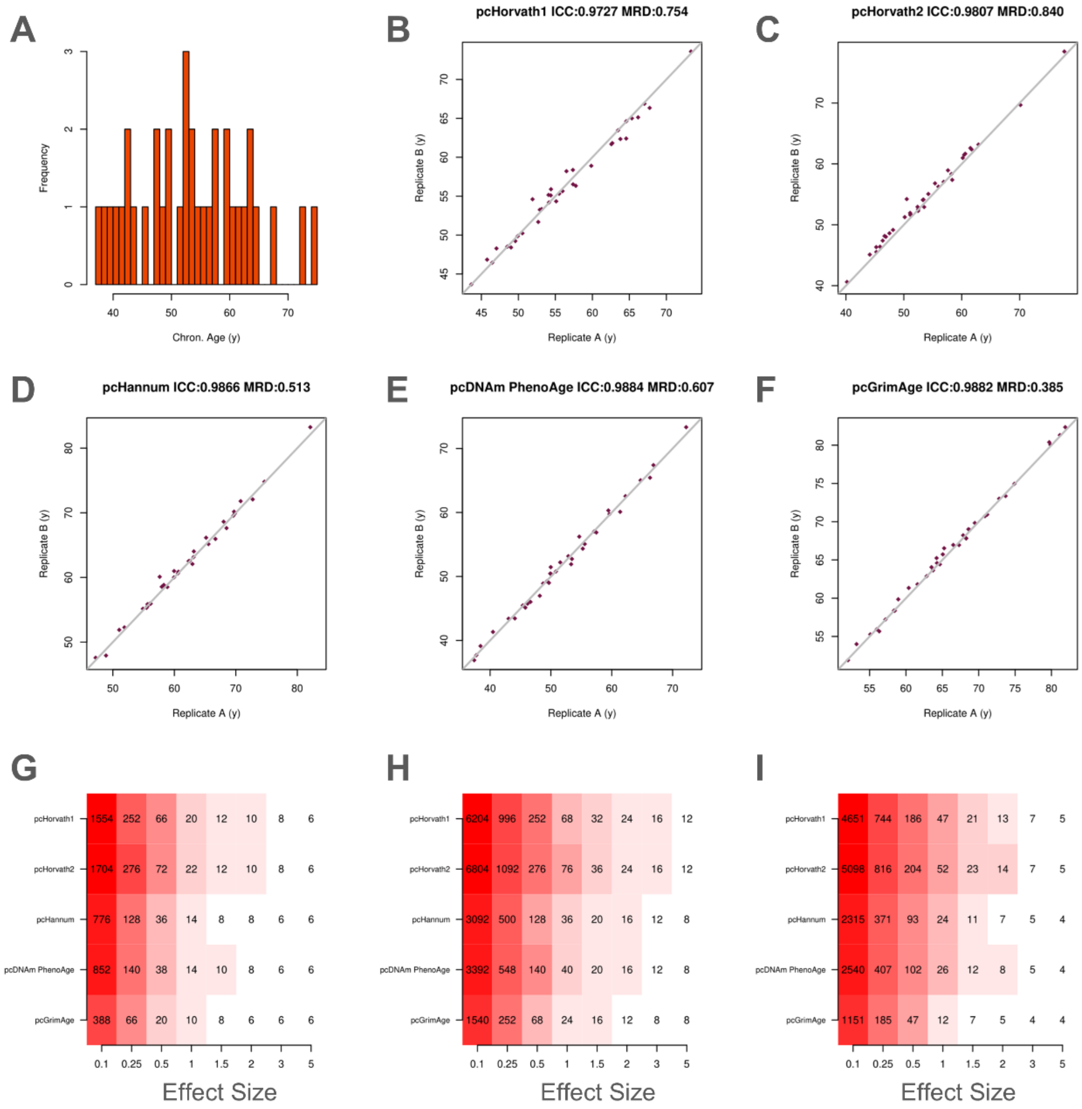

A
Frequency
0 1 2 3
40 50 60 70
Chron. Age (y)
B
pcHorvath1 ICC:0.9727 MRD:0.754
Replicate B (y)
45 50 55 60 65 70
45 50 55 60 65 70
Replicate A (y)
C
pcHorvath2 ICC:0.9807 MRD:0.840
Replicate B (y)
40 50 60 70
40 50 60 70
Replicate A (y)
D
pcHannum ICC:0.9866 MRD:0.513
Replicate B (y)
50 60 70 80
50 60 70 80
Replicate A (y)
E
pcDNAm PhenoAge ICC:0.9884 MRD:0.607
Replicate B (y)
40 50 60 70
40 50 60 70
Replicate A (y)
F
pcGrimAge ICC:0.9882 MRD:0.385
Replicate B (y)
55 60 65 70 75 80
55 60 65 70 75 80
Replicate A (y)
G
pcHorvath1 1554 252 66 20 12 10 8 6
pcHorvath2 1704 276 72 22 12 10 8 6
pcHannum 776 128 36 14 8 8 6 6
pcDNAm PhenoAge 852 140 38 14 10 8 6 6
pcGrimAge 388 66 20 10 8 6 6 6
0.1 0.25 0.5 1 1.5 2 3 5
Effect Size
H
pcHorvath1 6204 996 252 68 32 24 16 12
pcHorvath2 6804 1092 276 76 36 24 16 12
pcHannum 3092 500 128 36 20 16 12 8
pcDNAm PhenoAge 3392 548 140 40 20 16 12 8
pcGrimAge 1540 252 68 24 16 12 8 8
0.1 0.25 0.5 1 1.5 2 3 5
Effect Size
I
pcHorvath1 4651 744 186 47 21 13 7 5
pcHorvath2 5098 816 204 52 23 14 7 5
pcHannum 2315 371 93 24 11 7 5 4
pcDNAm PhenoAge 2540 407 102 26 12 8 5 4
pcGrimAge 1151 185 47 12 7 5 4 4
0.1 0.25 0.5 1 1.5 2 3 5
Effect Size
